# Activity-dependent glycine release from astrocytes controls hippocampal synaptic plasticity and spatial memory

**DOI:** 10.64898/2026.12.04.771379

**Authors:** Jessica Abigail Feria Pliego, Petr Unichenko, Kirsten Bohmbach, Volker Eulenburg, Colin Jackson, Christian Henneberger

## Abstract

The hippocampus is only sparsely innervated by glycinergic fibers but displays significant activity-dependent glycine increases in CA1 stratum radiatum. This raises the question of how glycine is released. The glycine released in this brain region could act through inhibitory glycine receptors (GlyR), the NMDA receptor co-agonist binding site and GluN3A containing excitatory glycine receptors. However, the functional effect of activity-dependent glycine release has not been established. To address these questions, we combined multiphoton imaging of extracellular glycine with pharmacology and electrophysiology to analyse the mechanism and functional role of glycine release. Our findings implicate glutamate receptor activation and glutamate uptake in activity-dependent glycine release through glycine transporter 1 (GlyT1), consistent with reversal of its transport direction during synaptic activity. Using astrocyte-specific GlyT1 deletion, we show that astrocytes are the main source of activity-dependent glycine release in this brain region. Astrocytic GlyT1 deletion enhanced synaptic long-term potentiation, with the genotype-dependent difference no longer detectable during GlyR blockade, and impaired object-location memory performance. These findings reveal previously unrecognized roles of astrocytic glycine signalling in hippocampal plasticity and spatial memory.

## Introduction

Glycine is well known to mediate fast inhibitory neurotransmission via strychnine-sensitive glycine receptors (GlyR) (Legendre, 2001). It also enables canonical NMDA receptor function through binding to the NMDA receptor co-agonists binding site (Johnson & Ascher, 1987) and directly activates GluN3A-containing excitatory NMDAR receptors (Bossi *et al*., 2023). All three signalling targets are present in the hippocampus: Glycinergic activation of inhibitory GlyRs was demonstrated to reduce neuronal excitability (Chattipakorn & McMahon, 2002; Keck *et al*., 2008; Bohmbach *et al*., 2026) whereas glycine binding to the NMDA receptor co-agonist binding site controls dendritic excitability and synaptic plasticity (Papouin *et al*., 2012; Le Bail *et al*., 2015; Bohmbach *et al*., 2026). More recently, GluN3A-containing receptors were shown to play an important role in hippocampal synaptic signalling and plasticity (Hurley *et al*., 2024; Pizzamiglio *et al*., 2025). Finally, the recently identified metabotropic glycine receptor GPR158 (Laboute *et al*., 2023) is expressed in the hippocampus (Endo *et al*., 2022).

However, whether these signalling targets are activated by rapid activity-dependent glycine release and/or through homeostatically maintained resting glycine concentrations is incompletely understood for this brain region. Glycinergic terminals were reported to be scarce in the hippocampus (Zeilhofer *et al*., 2005; Fenech *et al*., 2024) and extracellular glycine levels are thought to be controlled via membrane transporters such as glycine transporter (GlyT) 1 and 2. Indeed, we and others have previously demonstrated that acute pharmacological inhibition and deletion of GlyT1 increases extracellular glycine levels (Bergeron *et al*., 1998; Martina *et al*., 2004; Tsai *et al*., 2004; Sipilä *et al*., 2014; Zhang *et al*., 2018). In addition, we have shown that stimulation of glutamatergic CA3-CA1 axons rapidly increases extracellular glycine, which required intact glycine transport and suggested an activity-induced reversal of the direction of glycine transport (Zhang *et al*., 2018). However, because glycine transporters are expressed by both neurons and astrocytes (Zafra *et al*., 1995; Cubelos *et al*., 2005) it remained unclear, which cell type is the source of activity-dependent glycine release, what the underlying mechanisms are, and what its role in the hippocampus is.

Here, we show that astrocytic GlyT1 mediates activity-dependent glycine release and is, consistent with transporter reversal, driven by glutamate receptor and transporter activity. We further demonstrate that astrocytic GlyT1 deletion enhances synaptic long-term potentiation, and provide evidence implicating inhibitory GlyRs in this effect. Importantly, astrocytic GlyT1 deletion impaired object-location memory performance.

## Results

### Glutamate receptor activation and glutamate transport regulate extracellular glycine

We first investigated the link between synaptic activity in the CA3-CA1 synaptic circuit and activity-dependent increases of extracellular glycine levels. Glycine levels were monitored in the CA1 stratum radiatum of acute hippocampal slices using the FRET-based glycine sensor GlyFS (**Fig. 1a-b**) (Zhang *et al*., 2018). They are reported as the intensity ratio of the donor to acceptor fluorescence (R). R was normalized to the ratio observed in saturating glycine concentrations applied at the end of the experiment (R_MAX_) to obtain a measure more directly related to extracellular glycine concentrations (**Fig. 1c**) (Zhang *et al*., 2018). Glycine levels are reported as R/R_MAX_ throughout this work. In line with our previous findings (Zhang *et al*., 2018), extracellular glycine levels increased during high-frequency stimulation (HFS) of Schaffer collateral CA3-CA1 synapses in acute hippocampal slice from rat (1s, 100 Hz; **Fig. 1d**). No changes in extracellular glycine were detected without HFS over the recording period (3 s; **Fig. 1e**) and, as expected, no changes of R were detected during HFS when GlyFS’ binding site for glycine was pre-saturated by exogenous glycine (**Fig. 1f**). We further confirmed that neuronal action potential firing is required for glycine release by showing that HFS-induced glycine increases are prevented by adding the sodium channel inhibitor TTX (1 µM) to the extracellular solution (**Fig. 1g**). Together, these observations tie HFS-induced glycine release to the activity of glutamatergic CA3-CA1 synaptic connections.

**Figure 1:**
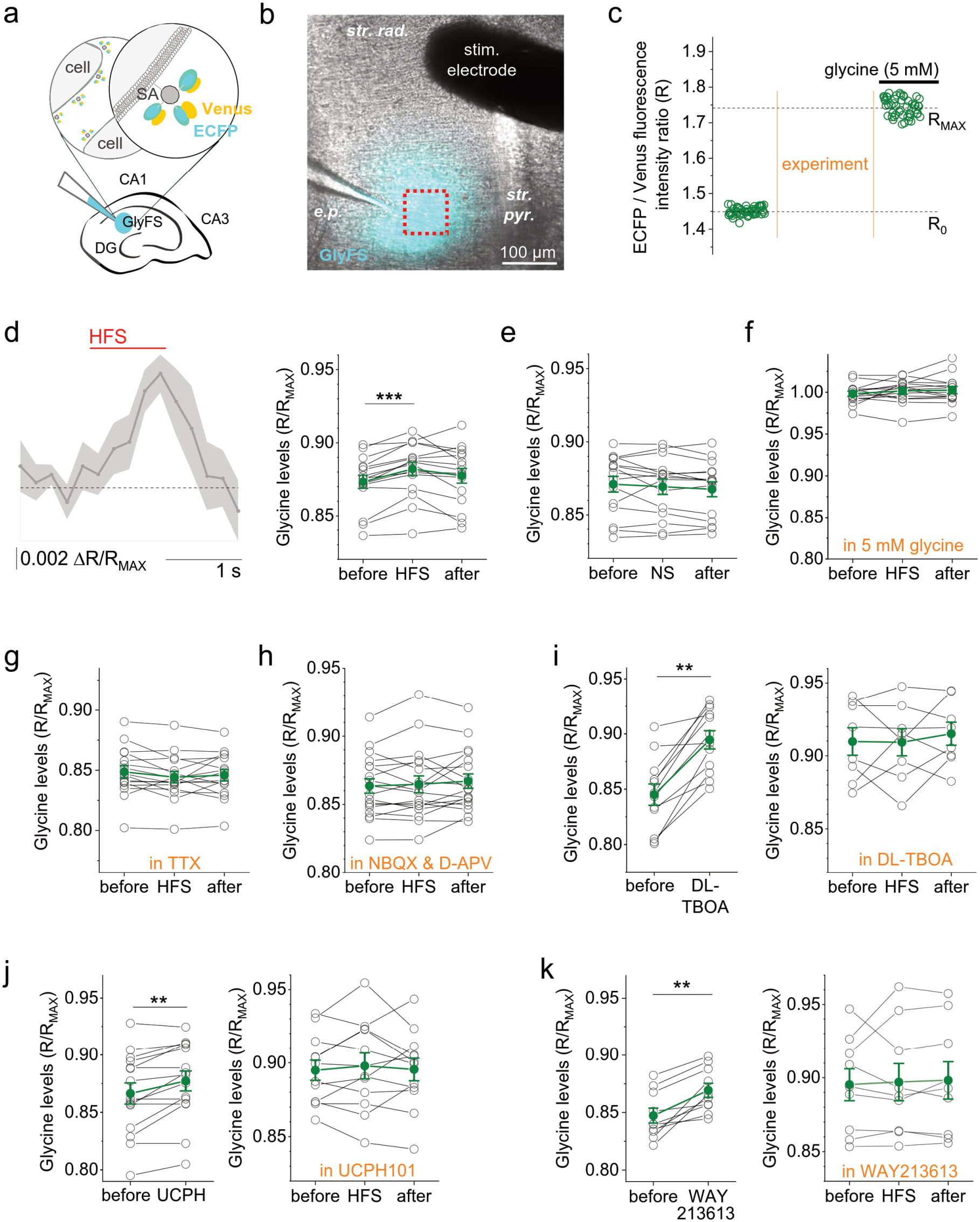
Glutamate receptor activation and glutamate transport regulate extracellular glycine signalling. **a)** Schematic representation of the FRET-based glycine sensor GlyFS immobilized in biotinylated acute hippocampal slices (CA1, stratum radiatum) via a streptavidin linker (SA) (Zhang *et al*., 2018) after injection into acute hippocampal slices. **b)** Representative example of a transmitted light tissue image overlaid with the ECFP fluorescence of GlyFS (cyan), extracellular recording pipette (e.p.) in stratum radiatum (str. rad., str. pyr. for stratum pyramidale) and region of interest (ROI, red box) for analysis. **c)** Experimental protocol: The ECFP/Venus fluorescence intensity ratio (R) of GlyFS was tracked over time in ROIs during a baseline recording (R_0_), the different experiments and recorded again after applying 5 mM glycine to saturate the GlyFS ligand binding site (R_MAX_). To estimate levels of extracellular glycine, R was determined before and during saturation of the sensor with glycine 5 mM. R/R_MAX_ and ΔR/R_MAX_ (= (R - R_0_) / R_MAX_) were used to illustrate and quantify glycine levels and their changes during experiments. **d)** Extracellular glycine levels were monitored for one second before, during and after a single high-frequency stimulation (HFS, 100 Hz for 1 s) of CA3-CA1 synapses. Left panel: Time course of extracellular glycine. Line and shaded area represent mean ± SEM. Right panel: A significant glycine increase was detected during HFS (P = 0.0028 one-way RM ANOVA, P < 0.0005 post-hoc Dunnett test before vs. HFS, before: 0.873 ± 0.0045, HFS: 0.882 ± 0.0046, after: 0.877 ± 0.005, n = 16). **e)** No such increase was observed in control experiments without stimulation (P = 0.239, one-way RM ANOVA, before: 0.871 ± 0.0054, NS: 0.869 ± 0.0053, after: 0.868 ± 0.0051, n = 15). **f)** Saturation of GlyFS’ ligand binding site with exogenous glycine occluded recording of glycine responses (P = 0.3429, one-way RM ANOVA, before: 0.999 ± 0.003, HFS: 1.001 ± 0.0037, after: 1.002 ± 0.0043, n = 15). **g)** Bath application of TTX (1 µM) prevented the HFS-induced increase in extracellular glycine (P = 0.21, one-way RM ANOVA, before: 0.849 ± 0.005, HFS: 0.844 ± 0.0047, after: 0.846 ± 0.0047, n = 16). **h)** Similarly, HFS did not induce a glycine increase in the presence of the AMPAR and NMDAR blockers NBQX (10 µM) and APV (50 µM), respectively (P = 0.385, one-way RM ANOVA, before: 0.864 ± 0.0053, HFS: 0.865 ± 0.0061, after: 0.867 ± 0.0053, n = 18). **i)** Left panel: Application of the wide spectrum glutamate transporters inhibitor DL-TBOA (200 µM) increased glycine resting levels (P < 0.001, paired t-test, aCSF: 0.853 ± 0.0124, DL-TBOA: 0.893 ± 0.0077, n = 12). Right: No further increase in the extracellular glycine levels during HFS was detected in the presence of DL-TBOA (P = 0.528, one-way RM ANOVA, before: 0.910 ± 0.0094, HFS: 0.909 ± 0.0093, after: 0.915 ± 0.0079, n = 8). **j.** Left panel: Bath application of the GLAST inhibitor UCPH101 (10 μM) increased extracellular resting glycine levels (P = 0.0022, paired t-test, before: 0.866 ± 0.0091, UCPH101: 0.877 ± 0.0087, n = 15). Right panel: GLAST inhibition prevented HFS-induced glycine increases (P = 0.756, one-way RM ANOVA, before: 0.895 ± 0.0068, HFS: 0.898 ± 0.0088, after: 0.895 ± 0.0077, n = 12). **k)** Left panel: Glt-1 inhibitor WAY213613 (200 nM) increased extracellular glycine resting levels (P = 0.0011, paired t-test, before: 0.847 ± 0.0065, WAY213613: 0.869 ± 0.0061, n = 10). Right panel: WAY213613 prevented HFS-induced increases of extracellular glycine (P = 0.754, one-way RM ANOVA, before: 0.895 ± 0.0108, HFS: 0.897 ± 0.0129, after: 0.898 ± 0.0127, n = 9). Gray circles represent individual data points. The mean is shown in green. All values are reported as mean ± SEM.

Therefore, we next asked if glycine release is driven by glutamate receptor activity and/or glutamate uptake. We first inhibited AMPA and NMDA receptors pharmacologically by adding NBQX (10 µM) and D-APV (50 µM) to the extracellular solution, which had no significant effect on basal glycine levels (P = 0.596, paired sample t-test, n = 10, not shown) and prevented HFS-induced glycine release (**Fig. 1h**). This indicates that glutamate receptor activation leads to glycine release. We next tested the role of glutamate uptake using the broad glutamate transporter inhibitor DL-TBOA (200 µM). Acute pharmacological inhibition of glutamate transporters first increased basal glycine levels and then prevented further increases in extracellular glycine during HFS (**Fig. 1i**). Because glutamate uptake inhibition leads to rapid accumulation of extracellular glutamate (Haustein *et al*., 2014; Kopach *et al*., 2020), it is likely that the resulting glutamate receptor activation is driving the observed persistent glycine increase, which also occludes further HFS-induced glycine release and/or prevents its detection because of GlyFS saturation. Next, we further examined the contribution of individual glutamate transporter subtypes. Acute pharmacological inhibition of GLAST by UCPH101 (10 µM) increased basal glycine levels and the increase in extracellular glycine during HFS was no longer detectable (**Fig. 1j**). Similar observations were made after inhibition of GLT1 by WAY213613 (200 nM). Because the effects of UCPH101 and WAY213613 on resting extracellular glycine levels were smaller than those induced by DL-TBOA (**Fig. S1**), both glutamate transporters subtypes individually play a role in extracellular glycine homeostasis. Together these experiments directly link glutamate receptor and transporter activity to extracellular glycine homeostasis and glycine release.

### Glycine transporters regulate activity-dependent glycine release

We next asked how glutamate receptor and transporter activity could underlie glycine release. Because there is little to no glycinergic innervation of the CA1 stratum radiatum of the hippocampus by glycinergic axons (Zeilhofer *et al*., 2005), non-synaptic and transporter mediated glycine release is likely. Glycine transport via the glycine transporters (GlyT) 1 and 2 and its direction depend on the transmembrane voltage and sodium gradient. A depolarized membrane potential and high intracellular sodium favour the transport of glycine from the cytosol to the extracellular space, specifically through GlyT1 (Roux & Supplisson, 2000; Huang *et al*., 2004; Aubrey *et al*., 2005; Supplisson, 2024). Both have been observed after glutamate receptor and transporter activation. Postsynaptic activity and glutamate receptor activation have been linked to extracellular K+ increases, which depolarize nearby neurons and astrocytes (Poolos *et al*., 1987; Ge & Duan, 2007; Henneberger & Rusakov, 2012; Shih *et al*., 2013). Similarly, electrogenic glutamate uptake increases intracellular sodium and depolarizes the cell membrane (Danbolt, 2001; Rose *et al*., 2017). Both mechanisms could trigger the release of glycine after glutamatergic synaptic activity. Therefore, we tested if pharmacological inhibition of GlyT1 inhibits HFS-induced glycine increases.

Because most GlyT1 inhibitors are glycine derivatives (**Fig. 2a**), their potential binding to GlyFS was evaluated before testing their effect in hippocampal slices. For this purpose, the GlyFS fluorescence intensity ratio (R) was determined in increasing concentrations of the GlyT1 transporter inhibitors NFPS, n-ethyl glycine (NEG) and sarcosine (Aubrey & Vandenberg, 2001; Werdehausen *et al*., 2015) in a cell-free physiological solution. NFPS did not induce a GlyFS response at concentrations up to 10 µM (**Fig. 2b**) whereas NEG (**Fig. 2c**) and sarcosine (**Fig. 2d**) induced a significant GlyFS response > 200 µM and ≥ 200 µM, respectively. We therefore selected NFPS (5 µM) and NEG (200 µM) for subsequent experiments. In acute hippocampal slices, both NFPS and NEG acutely increased basal glycine levels (**Fig. 2e-f** left panels), which is in line with our previous report of elevated glycine upon GlyT1 inhibition (Zhang et al. 2018), and the effect NFPS and NEG on basal glycine levels did not differ (P = 0.468, unpaired t-test, n = 17 and 13). Under these conditions of GlyT1 blockade and elevated extracellular glycine, HFS did not further increase extracellular glycine (**Fig. 2e-f**, right panels).

**Figure 2:**
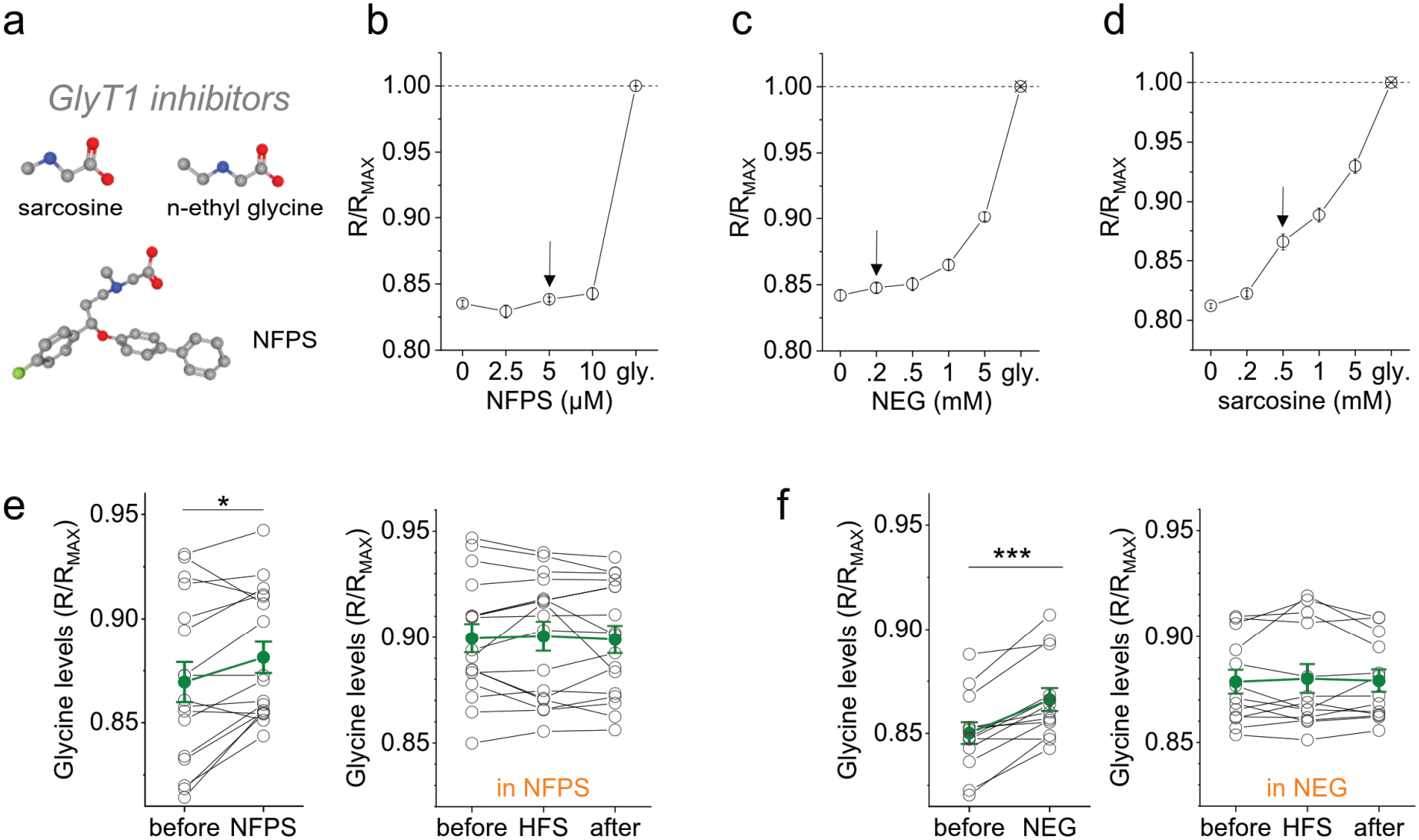
GlyT1 inhibition elevates basal extracellular glycine and occludes activity-dependent glycine increases. **a)** Chemical structure of glycine transporter inhibitors. PubChem identifiers: 1088 (sarcosine), 136542 (n-ethyl glycine), 5311283 (NFPS). **b-d)** Effect of increasing concentrations of glycine transporter inhibitors on the GlyFS fluorescence intensity ratio in solution. Normalized to R_MAX_ recorded in saturating glycine (gly.). **b)** GlyFS displayed no significant response to NFPS (P = 0.33, one-way RM ANOVA, n = 6), nor to NEG up to 0.2 mM (**c**, P < 0.0001, one-way RM ANOVA, P = 0.075 Tukey test for 0 vs. 0.2 mM NEG, P < 0.005 for 0 vs. all the other NEG concentrations tested, n = 12). **d)** GlyFS shows strong responsiveness to sarcosine concentrations higher than 0.2 mM (P < 0.0001, one-way RM ANOVA, P = 0.705 Tukey test for 0 vs. 0.2 mM sarcosine, P < 0.0001 for 0 vs. all the other sarcosine concentrations tested, n = 6). Arrows indicate typical concentrations used for GlyT1 blockade in acute slices. **e)** Left panel: Bath application of the GlyT1 inhibitor NFPS (5 μM) increased extracellular glycine resting levels (P = 0.0118, paired t-test, before: 0.870 ± 0.0096, NFPS: 0.881 ± 0.0075, n = 17). NFPS prevented HFS-induced glycine release (P = 0.83, one-way RM ANOVA, before: 0.900 ± 0.0067, HFS: 0.900 ± 0.0069, after: 0.899 ± 0.0065, n = 17). **f)** Left panel: NEG (200 µM) increased extracellular glycine resting levels (P = 0.0002, paired t-test, before: 0.850 ± 0.0052, NEG: 0.866 ± 0.0055, n = 13). Right panel: NEG abolished HFS-induced glycine release (P = 0.397, one-way Friedman ANOVA, before: 0.879 ± 0.0056, HFS: 0.880 ± 0.0068, after: 0.879 ± 0.0053, n = 13). Gray circles represent individual data points. The mean is shown in green. All values are reported as mean ± SEM.

### Glutamate uptake and depolarisation trigger glycine release via glycine transporter 1 (GlyT1)

The above results indicate that activity-dependent glycine release is driven by axonal glutamate release through a mechanism involving glutamate receptor activation, glutamate uptake and, likely, a GlyT1-mediated transport of glycine into extracellular space. However, the resting glycine increases observed after application of the transporter inhibitors could mask a subsequent HFS-induced glycine release because of GlyFS saturation. Therefore, we next asked if direct activation of glutamate uptake leads to glycine release and if that involves GlyT1. To selectively induce glutamate transporter activity, we locally applied D-aspartate (1 mM), a non-metabolizable glutamate transporter substrate, with a pressure pulse (**Fig. 3a**). All experiments involving local delivery of D-aspartate, and their respective controls, were performed in the presence of NBQX and D-APV. Alexa Fluor 633 (A633, 10 µM) was added to applied solutions to visualize the application (**Fig.3a**, yellow). We first validated the efficiency of the application system by applying glycine (5 mM), which indeed induced a strong GlyFS response (**Fig. 3b**). Importantly, local application of D-aspartate also increased extracellular glycine levels (**Fig. 3c**), suggesting that glutamate transporter activity is sufficient to trigger glycine release. To test whether this glycine increase requires GlyT1 activity, we locally applied D-aspartate together with the GlyT1 inhibitor NFPS. Under these conditions, glutamate transporter activation had no effect on extracellular glycine levels (**Fig. 3d**). This indicates that uptake of glutamate released from CA3-CA1 synapses can trigger glycine release via glutamate uptake, which, presumably via membrane depolarisation and intracellular Na^+^ accumulation, leads to glycine release into extracellular space via GlyT1.

**Figure 3:**
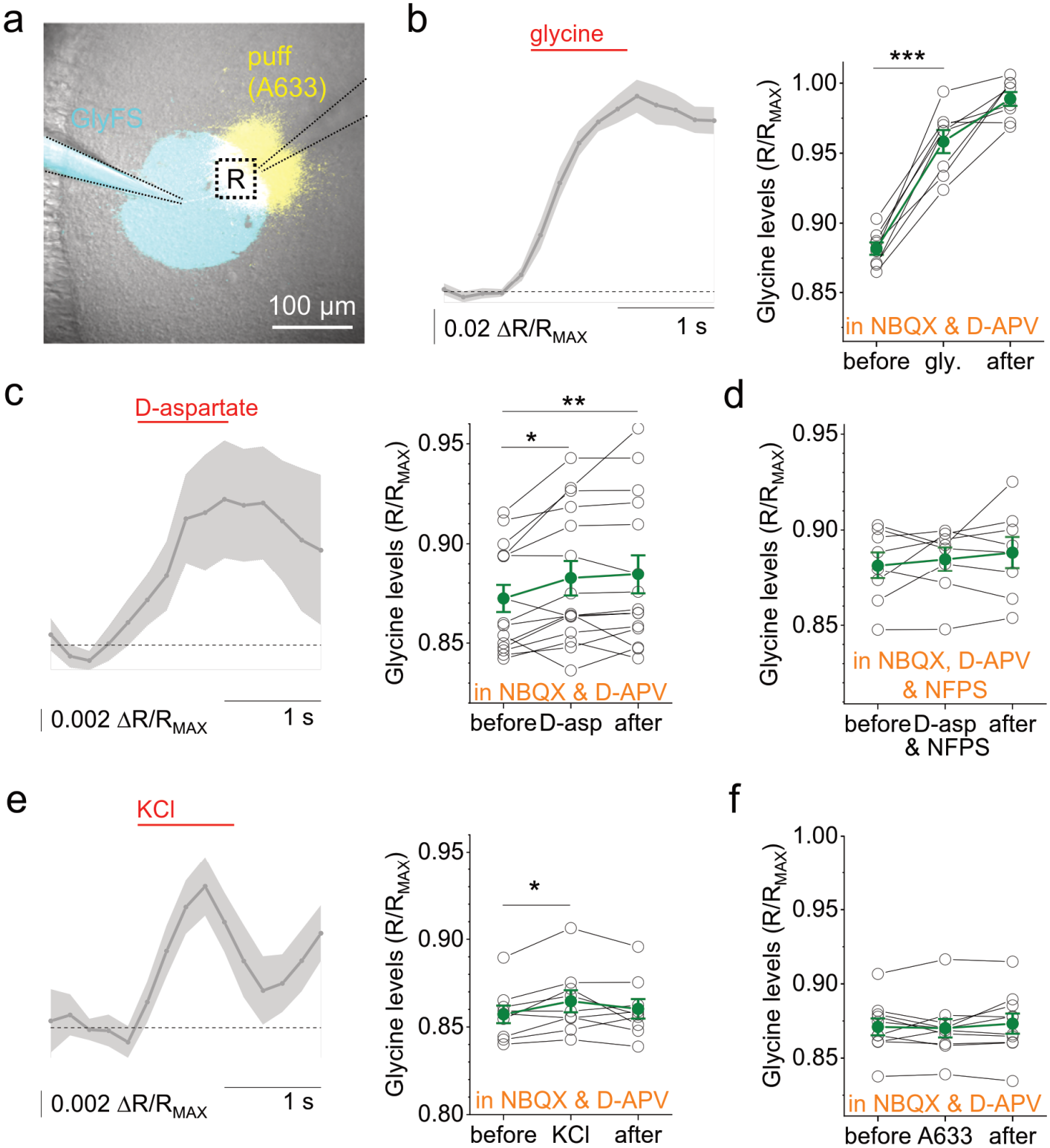
Glutamate uptake triggers glycine release via glycine transporter 1 (GlyT1). **a)** Representative example of local pressure-driven compound application (puff, Alexa Fluor 633, A633, 10 μM, yellow) in GlyFS-labelled (cyan) hippocampal tissue. Overlay of transmitted light image with ECFP and A633 fluorescence. Region of interest (R) placed for analysis in the overlapping region. **b)** Left panel: Glycine (5 mM) and A633 were focally injected for one second as a positive control. Right panel: A significant GlyFS response was detected in response to glycine injection (P < 0.0001 for one-way RM ANOVA and post-hoc Dunnett tests, before: 0.8818 ± 0.0044, gly.: 0.9582 ± 0.0083, after: 0.9887 ± 0.005, n = 8). **c)** Left panel: Local injection of the glutamate transporter substrate D-aspartate (D-asp. 1 mM, +A633) induced an increase in extracellular glycine (right panel, P = 0.0142, one-way RM ANOVA, P = 0.019, post-hoc Dunnett test before vs. D-asp., P = 0.0054 post-hoc Dunnett test before vs. after, before: 0.8722 ± 0.0068, D-asp.: 0.8825 ± 0.0088, after: 0.8845 ± 0.0097, n = 15). **d)** Response to local injection of D-aspartate was absent in presence of NFPS (5 μM, P = 0.4328, one-way RM ANOVA, before: 0.8813 ± 0.0068, D-asp.: 0.8847 ± 0.0062, after: 0.8882 ± 0.0081, n = 8). **e)** Left panel: Effect of local application of KCl (10 mM, +A633). Right panel: Significant KCl-induced glycine release (P = 0.025, one-way RM, P = 0.014 post-hoc Dunnett test before vs. KCl, before: 0.8572 ± 0.005, KCl: 0.8646 ± 0.0063, after: 0.8603 ± 0.0056, n = 9). **f)** No GlyFS response after local application of A633 (P = 0.4856, one-way RM ANOVA, before: 0.871 ± 0.0057, A633: 0.8701 ± 0.0062, after: 0.8732 ± 0.0068, n = 10). Gray bands represent SEM. Gray circles represent individual data points. The mean is shown in green. All values are reported as R/R_MAX_ ± SEM.

This leaves open the question of how glutamate receptor activity contributes to activity-dependent glycine release (see **Fig. 1h**). A major consequence of synaptic activity and postsynaptic glutamate receptor activation is postsynaptic depolarisation and an extracellular K^+^ increase, which depolarizes nearby cells including astrocytes (Poolos *et al*., 1987; Ge & Duan, 2007; Henneberger & Rusakov, 2012; Shih *et al*., 2013; Armbruster *et al*., 2022). We therefore asked if local depolarization is sufficient for glycine release. This was tested by local application of KCl (10 mM) while monitoring nearby extracellular glycine levels, which revealed that, indeed, depolarization is sufficient to drive glycine release (**Fig. 3e**). To control for the mechanical stimulation associated with local pressure application, we also monitored glycine levels during local application of a control solution containing only A633. This did not induce a change of GlyFS-reported glycine levels irrespective of whether the glycine binding site of GlyFS was pre-saturated with exogenous glycine (5 mM, P = 0.283, one-way RM ANOVA, n = 6, not illustrated) or not (**Fig. 3f**). Together, these findings demonstrate that glutamate transporter activity and local elevation of extracellular K⁺ can each induce extracellular glycine increases, consistent with the proposed dependence of GlyT1-mediated glycine release on intracellular Na⁺ and membrane potential.

### Astrocytic GlyT1 mediates activity-dependent glycine release

In the hippocampus, GlyT1 is expressed predominantly by astrocytes but also by neurons, both pre- and postsynaptically (Zafra *et al*., 1995; Cubelos *et al*., 2005). Glutamate receptor activation during synaptic transmission depolarizes astrocytes (see above) and glutamate uptake is thought to be performed predominantly by astrocytes (Danbolt, 2001; Rose *et al*., 2017). This indicates that astrocytic GlyT1 is a likely candidate for mediating activity-dependent glycine release. For testing this hypothesis, we deleted GlyT1 selectively in astrocytes (GlyT1 aKO) crossing mice from the transgenic line Aldh1l1creERT2 (Srinivasan *et al*., 2016) with the GlyT1 fl/fl line (Eulenburg *et al*., 2010) and the reporter line flox-stop-tdTomato (Madisen *et al*., 2010). Cre-dependent recombination was induced by intraperitoneal tamoxifen injections, which leads to astrocyte-specific expression of tdTomato and deletion of GlyT1. Sham injected animals with the same genotype were used as control (**Fig. 4a**). On average, 95.1 ± 1.01 % (n = 20 acute slices from 11 mice) of the neuropil in CA1 stratum radiatum was covered by tdTomato-expressing astrocytes. This widespread tdTomato expression is consistent with extensive Cre-dependent recombination across astrocytic territories in CA1 stratum radiatum (Bushong *et al*., 2002).

**Figure 4:**
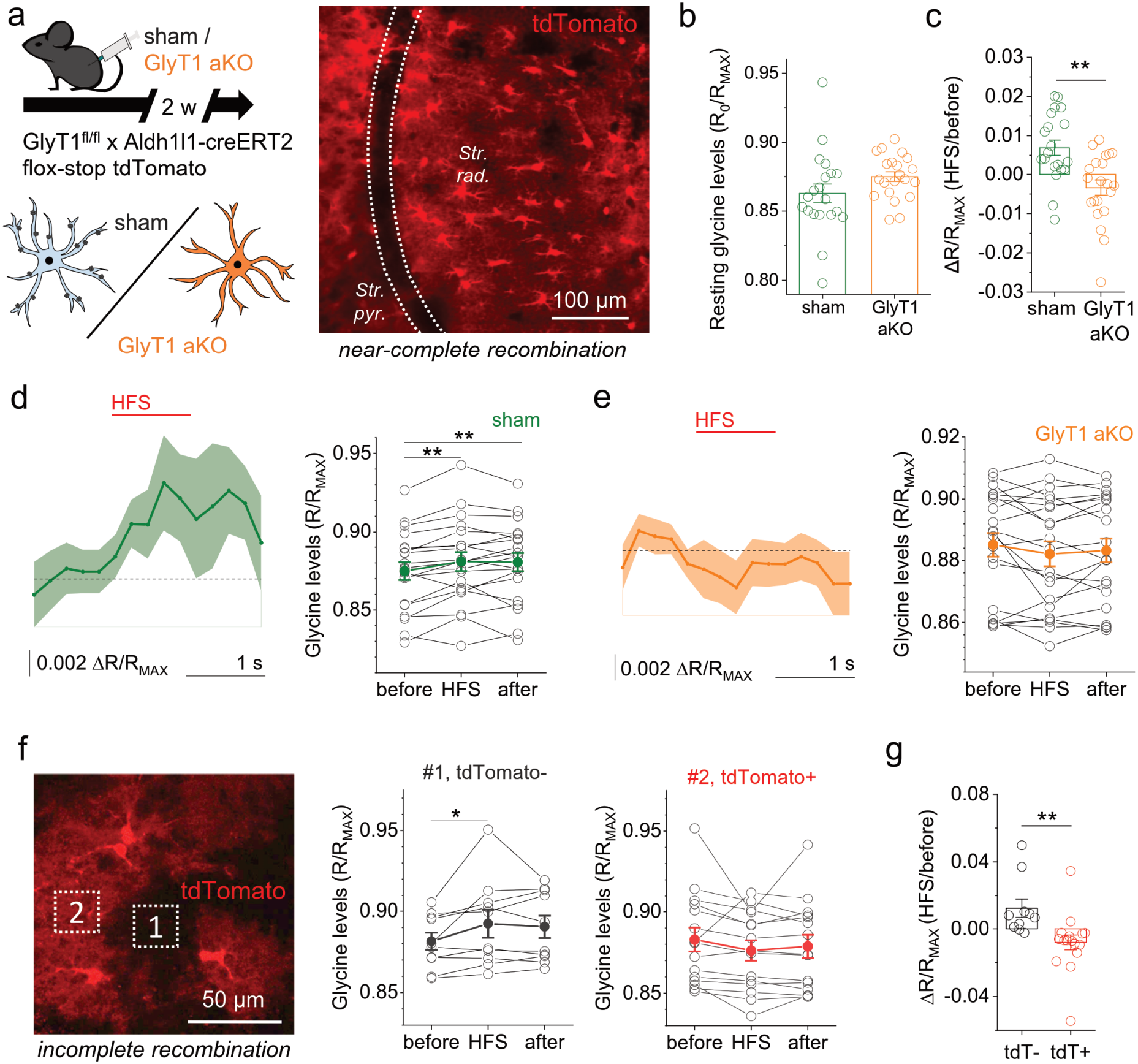
Astrocytic GlyT1 mediates activity-dependent glycine release. **a)** Left panel: Approach for tamoxifen-induced astrocyte-specific knockout (KO) of GlyT1 (GlyT1 aKO) and for reporter (tdTomato, tdT) expression, Right panel: Example of typical near-complete recombination indicated by widespread tdTomato expression in CA1 stratum radiatum (Str. rad., dotted outline of Str. pyramidale, Str. pyr.) **b)** No difference of basal glycine levels between slices from sham and GlyT1 aKO mice (P = 0.1207, t-test, sham: 0.8628 ± 0.0068 n = 20, GlyT1 aKO: 0.8749 ± 0.0035, n = 21). **c-e)** HFS-induced glycine changes (R/R_MAX_) in sham **(d)** and GlyT1 aKO **(e)** mice with time course in left panels. **d)** Significant glycine increase in sham-treated animals (P = 0.0033, one-way RM ANOVA, P=0.0045 post-hoc Dunnett test before vs. HFS) that persisted after HFS (P = 0.0078, post-hoc Dunnett test before vs. after, before: 0.8748 ±0.006, HFS: 0.8808 ± 0.006, after: 0.8804 ± 0.0058, n = 20). **e)** No HFS-induced extracellular glycine increase after astrocytic GlyT1 deletion (P = 0.1561, Friedman ANOVA, before: 0.8851 ± 0.0039, HFS: 0.8821 ± 0.004, after: 0.8835 ± 0.0042, n = 21). Comparison of glycine increases from **d** and **e** in **c** (P = 0.0006, t-test, sham: 0.0069 ± 0.0020, GlyT1 aKO: -0.0034 ± 0.0020, n = 20 and 21). **f)** HFS-induced changes in extracellular glycine in territories of astrocytes with GlyT1 deletion (ROI #2, tdTomato+) and without (ROI #1, tdTomato-). Left panel: illustration of tdTomato expression pattern and ROI placement. Middle panel: preserved HFS-induced glycine increase in tdTomato- ROIs (P = 0.038, one-way RM ANOVA, P = 0.0312 post-hoc Dunnett test before vs. HFS, before: 0.8815 ±0.0052, HFS: 0.8923 ± 0.0086, after: 0.8904 ± 0.0069, n = 10 ROIs). Right panel: no glycine increase tdTomato+ ROIs (P = 0.1075, one-way RM ANOVA, before: 0.880 ±0.0075, HFS: 0.8727 ± 0.0067, after: 0.8756 ± 0.0074, n = 16 ROIs). **g)** Comparison of HFS-induced glycine level change (ΔR/R_MAX_) in tdTomato- (tdT-) and tdTomato+ (tdT+) ROIs (P *=* 0.0001, Mann Whitney U-test, tdT-: 0.0122 ± 0.0055, tdT+: -0.0080 ± 0.0044, n = 10 and 16 ROIs from a total of 15 slices). Gray circles represent individual data points. The mean is illustrated as filled circles or bars. All values are reported as mean ± SEM.

Because previous experiments were performed in acute hippocampal slices from rats, we first confirmed that activity-dependent glycine release could also be detected in hippocampal slices from mice (**Fig. S2**). We then compared basal glycine levels between slices from sham and GlyT1 aKO mice and found no significant difference (**Fig. 4b**). Consistent with our previous experiments, HFS increased extracellular glycine levels in slices from sham mice (**Fig. 4c-d**). However, this increase was absent in slices from GlyT1 aKO mice (**Fig. 4e**, summary in **Fig. 4c**). This reveals that astrocytic GlyT1 is transporting glycine into extracellular space in response to HFS. We further investigated the spatial scale of glycine release by astrocytes. For this purpose, we identified the rare acute slices, in which GlyT1-KO astrocytes expressing tdTomato (tdT+) were adjacent to GlyT1-expressing astrocytes (tdT-) (**Fig. 4f**, left panel). We hypothesized that activity-dependent glycine release should be intact in tdT-negative ROIs (e.g. **Fig. 4f**, #1) but absent in tdT+ ROIs (e.g. **Fig. 4f** #2), if regulation of extracellular glycine is local and glycine spread is limited. This was indeed the case (**Fig. 4f** middle and right panel, **Fig. 4g**). Together these findings reveal that activity-dependent glycine release is mediated by astrocytic GlyT1 and controlled on the spatial scale of individual astrocytes or smaller.

### Astrocytic glycine release limits synaptic plasticity through glycinergic inhibition

After identifying the molecular mechanisms and cellular source of activity-dependent glycine release, we next investigated its role in shaping synaptic transmission and its plasticity. Because we here and previously found that stimulation paradigms typically used for inducing synaptic plasticity (i.e. HFS) are efficiently triggering glycine release (Zhang *et al*., 2018), we investigated HFS-induced long-term potentiation (LTP) of synaptic transmission next. LTP was induced at CA3-CA1 synapses by HFS of CA3-CA1 synapses (3 x 1s at 100 Hz) in acute hippocampal slices from sham and GlyT1 aKO mice (**Fig. 5a**). fEPSPs were recorded for at least 10 minutes before HFS (baseline) and for 30 minutes after HFS. HFS induced LTP in slices from both sham and GlyT1 aKO mice, but the magnitude of the LTP was higher in slices from GlyT1 aKO than in slices from sham mice (**Fig. 5b**). Basal axonal excitability, synaptic transmission and short-term plasticity did not differ between the groups because no difference between sham and GlyT1 aKO groups was detected in stimulus response curves of the axonal fiber volley amplitude (**Fig. 5c**) and of the fEPSP slope (**Fig. 5d**) and in paired-pulse stimulation experiments (**Fig. 5e**). This reveals that astrocytic glycine release via GlyT1 reduces the magnitude of LTP, because we detected no significant difference in resting extracellular glycine levels between groups (**Fig. 4b**) whereas the HFS-induced glycine increase was absent after astrocytic GlyT1 deletion (**Fig. 4e**).

**Figure 5:**
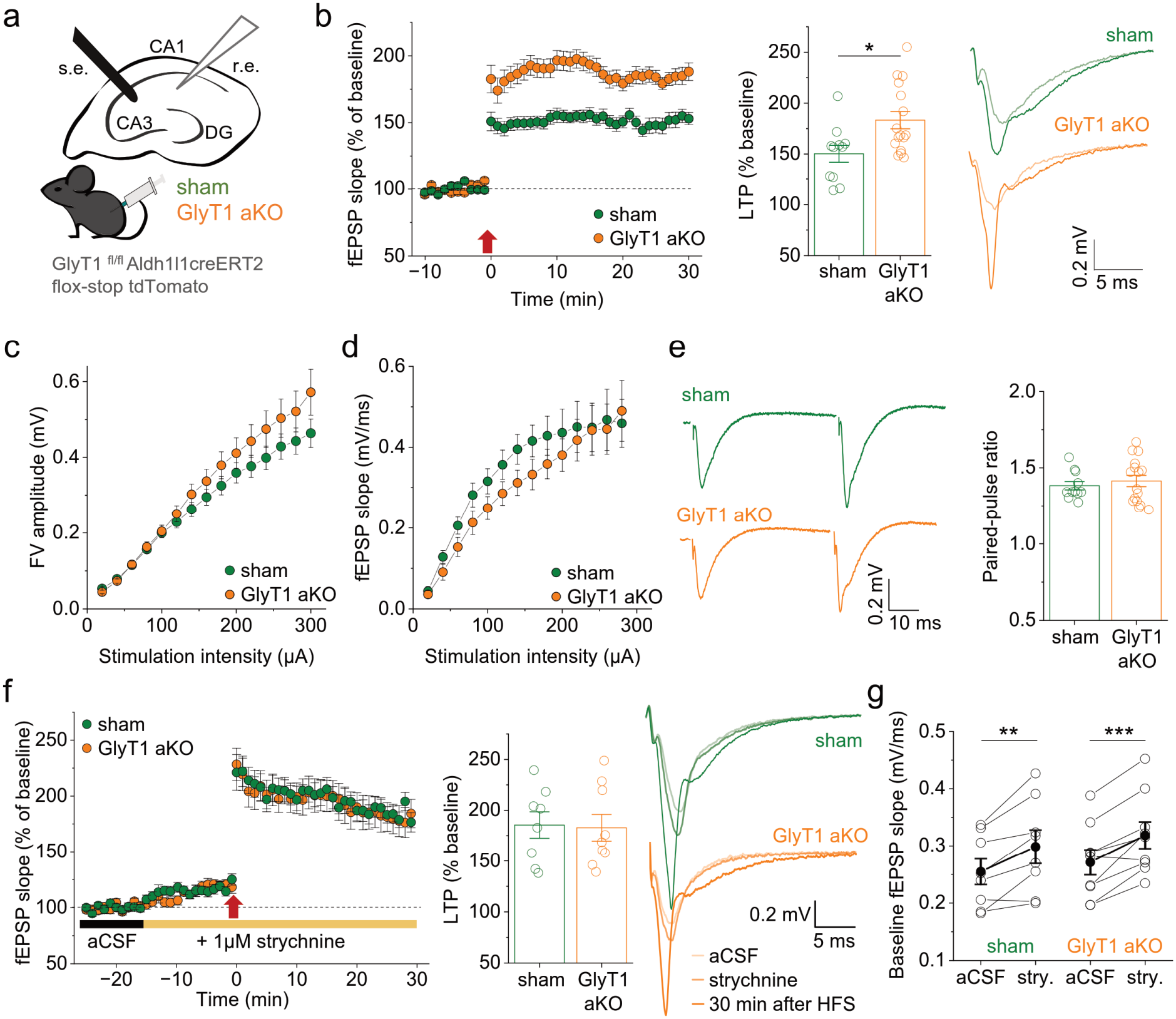
Astrocytic glycine release limits synaptic plasticity through glycinergic inhibition. **a)** Experimental strategy for testing how the conditional knockout of astrocytic GlyT1 affects synaptic transmission and plasticity. **b)** Left panel: fEPSP slope time course in slices from sham and GlyT1 aKO mice before and after LTP-induction (HFS, red arrow). Middle panel: Astrocytic GlyT1 deletion enhances hippocampal LTP (P *=* 0.017, Mann-Whitney U-test, sham: 150.28 ± 8.29 %, GlyT1 aKO: 183.31 ± 8.45 %, n = 11 for sham and 16 for GlyT1 aKO). Right panel: representative example fEPSPs before (light colours) and 30 minutes after LTP induction (dark colours). **c-d)** Dependence of the fibre volley amplitude and fEPSP slope on stimulus intensity. No significant differences between slices from sham and GlyT1 aKO (P *=* 0.97 for **c** and 0.056 for **d**, respectively, two-way RM ANOVA, n = 10 and 16 for sham and GlyT1 aKO for both panels). **e)** Paired-pulse behaviour of synaptic transmission (50 ms interstimulus interval). Left panel: example traces. Right panel: No difference in paired-pulse ratio (slope 2 / slope 1) between sham and GlyT1 aKO groups (P *=* 0.54, t-test, sham: 1.383 ± 0.027, GlyT1 aKO: 1.41 ± 0.036, n = 11 and 16, respectively). **f)** Left panel: Testing the role of glycine receptors in glycinergic control of LTP by adding strychnine (str., 1 µM) to the extracellular solution. Red arrow indicates LTP induction (HFS). Middle panel: In the presence of strychnine, no difference in LTP was detected between groups (P *=* 0.886, two sample t-test, sham: 185.5 ± 13.02 %, GlyT1 aKO: 182.8 ± 13.14 %, n = 8 and 9 for sham and GlyT1 aKO, relative to pre-stry. baseline, dashed line left panel, also see text). Right panel: example fEPSPs at the beginning (light line), just before HFS in stry. (line) and 30 min after HFS (dark line). **g)** Bath application of strychnine increased fEPSP slopes in the sham group (aCSF: 0.254 ± 0.022 mV/ms, stry.: 0.298 ± 0.029 mV/ms, P = 0.0071, paired t-test, n = 8) and GlyT1 aKO group (aCSF: 0.2708 ± 0.023 mV/ms, stry. 0.318 ± 0.0234 mV/ms, P = 0.0009, paired t-test, n = 9). Empty circles represent individual data points. Means are shown as filled circles and bar plots. All values are reported as mean ± SEM.

We next hypothesized that activity-dependent glycine release boosts glycinergic inhibition during HFS and counteracts synaptic excitation, because CA1 pyramidal cells express inhibitory glycine receptors (GlyRs) (Chattipakorn & McMahon, 2002). To test this, we induced LTP during acute pharmacological inhibition of GlyR by strychnine (1 µM, **Fig. 5f-g**). fEPSPs were recorded for at least 10 minutes prior to this pharmacological manipulation and fEPSPs slopes were normalized to the mean baseline value recorded in aCSF before strychnine application. Strychnine was then bath applied 15 minutes before HFS, and the pre-strychnine baseline was used for the comparison in **Fig. 5f**. Strychnine slightly increased the basal fEPSP slope in both sham and GlyT1 aKO slices (**Fig. 5g**) but this increase did not differ between groups (P = 0.817, two-sample t test, n = 8 and 9). In the continued presence of strychnine, HFS reliably induced LTP in both groups but without a difference in LTP between the groups 30 minutes after HFS (**Fig. 5f**). The same was observed when the potentiation was calculated relative to the 5 minutes just before HFS (i.e. in strychnine, = 100%, sham: 159 ± 19 %, GlyT1 aKO: 148 ± 26 %, P = 0.713, unpaired t-test). Together, these results demonstrate that the enhanced LTP observed after astrocytic GlyT1 deletion is no longer detectable during GlyR blockade. This is consistent with a model in which activity-dependent glycine release from astrocytes limits LTP through activation of inhibitory GlyRs.

### Spatial memory is shaped by astrocytic glycine release

Because LTP is thought to be a cellular correlate of learning, we next asked if astrocytic GlyT1 deletion affects hippocampus dependent memory performance. To this end, we evaluated object location memory (OLM), which requires the hippocampus for memory encoding, consolidation and retrieval (Vogel-Ciernia & Wood, 2014), in sham and GlyT1 aKO mice. After sham or tamoxifen treatment, mice underwent 5 days of handling and 3 days of habituation. To match the age of the mice used in acute hippocampal slices experiments, OLM was tested two weeks after sham or tamoxifen treatment (**Fig. 6a**). To evaluate locomotion and anxiety-like behaviour, we used the open field test (**Fig. 6b**), in which mice were placed in an open field arena and allowed to explore it freely for 10 min. The total distance travelled and time in movement (**Fig. 6c**) as well as the relative cumulative time that mice spent in the outer zone of the arena (**Fig. 6d**) did not differ between groups. During the following training phase of the OLM test (acquisition of spatial memory), two identical objects were placed inside the open field arena, and mice were allowed to freely explore them for 10 minutes (**Fig. 6e**). To test OLM, one object was relocated for the test phase, and it was quantified to which extent mice explored the object with new location more intensely. OLM performance was determined 3 hours after training (**Fig. 6f-g**) by calculating the discrimination index, which reflects the preferential investigation of the moved object, and the change of exploration time of both objects between acquisition and test sessions. We found that sham animals showed a significant preference for the moved object, which was absent in GlyT1 aKO mice (**Fig. 6f**), whereas no differences were found in exploration times, total distance moves, time in movement and velocity (**Fig. 6f**, **Fig. S3b-c**). Taken together, these results indicate that astrocytic GlyT1 contributes to spatial memory, which suggests that activity-dependent glycine release from astrocytes shapes spatial memory performance.

**Figure 6:**
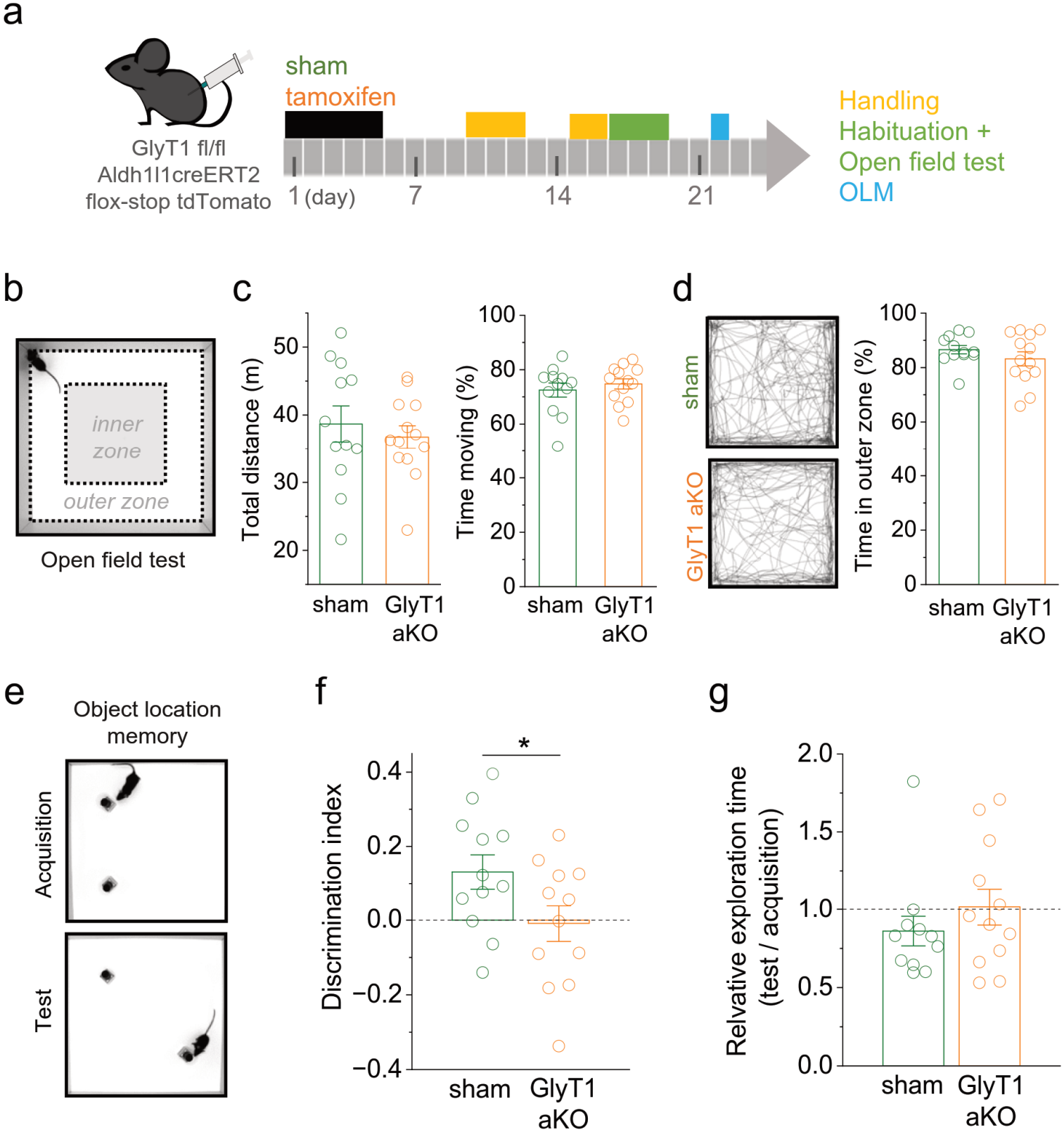
Astrocytic GlyT1 deletion impairs object-location memory performance. **a)** Approach for astrocyte-specific GlyT1 deletion and timeline of behavioural experiments (open field test at start of habituation, object location memory, OLM). **b)** Schematic representation of the open field arena with inner zone for open field test. **c)** Left panel: no difference in the total distance travelled within 10 minutes of free exploration between the sham group and deletion of astrocytic GlyT1 (P *=* 0.5378, unpaired t-test, sham: 38.67 ± 2.66 m, GlyT1 aKO: 36.74 ± 1.67 m, n = 12 and 13 mice). Right panel: no difference in time in movement between groups (P *=* 0.485, unpaired t-test, sham: 72.52 ± 2.59 %, GlyT1 aKO: 74.75 ± 1.86 %, n = 12 and 13 mice). **d)** Cumulative time spent in the open field arena outer zone did not differ between experimental groups. Left panel: example movement pattern for both groups. Right panel: quantification (P *=* 0.28, unpaired test, sham: 86.58 ± 1.54 %, GlyT1 aKO: 83.20 ± 2.59, n = 12 and 13 mice). **e)** Example of the OLM test. Upper panel: learning phase with two objects. Lower panel: test phase with one object moved. The OLM test was run 3 hours after acquisition. **f)** Sham mice showed significant object discrimination (P = 0.0161, one population t-test, sham: 0.13 ± 0.046, n = 12) and a higher discrimination index than GlyT1 aKO (P = 0.0489, unpaired t-test), which displayed no object discrimination (P = 0.864, one population t-test, GlyT1 aKO: -0.0085 ± 0.048, n = 12). **g)** No significant changes in exploration time during the test phase (P = 0.169 and 0.898, one population t-tests, P *=* 0.3123, two-population t-test, sham: 0.86 ± 0.095, GlyT1 aKO: 1.02 ± 0.12, n = 12 mice per group). All values are reported as mean ± SEM.

## Discussion

By direct optical analysis of extracellular glycine dynamics in the hippocampal CA1 region we examined how bursts of glutamatergic synaptic activity transiently increase extracellular glycine levels in a brain region without significant glycinergic innervation (Zeilhofer *et al*., 2005). We found that these increases are mediated by the glycine transporter GlyT1 in astrocytes. It is well established that at rest glycine transporters maintain a low resting glycine concentration (Bergeron *et al*., 1998; Berger *et al*., 1998; Chen *et al*., 2003; Martina *et al*., 2004; Sipilä *et al*., 2014; Zhang *et al*., 2018; Supplisson, 2024; Bohmbach *et al*., 2026). However, the dependence of their electrogenic glycine transport on the transmembrane potential and sodium gradient can lead to their reversal when the membrane depolarises and/or intracellular sodium increases (Roux & Supplisson, 2000; Huang *et al*., 2004; Aubrey *et al*., 2005; Supplisson, 2024). For astrocytes, these conditions are met during increased synaptic transmission, which results from at least two mechanisms. First, glutamate is cleared from extracellular space mostly by astrocytes in the hippocampus (Danbolt, 2001; Rose *et al*., 2017) and their sodium-dependent electrogenic uptake leads to cytosolic sodium accumulation and significant inward current flow (Diamond *et al*., 1998; Meeks & Mennerick, 2007; Langer & Rose, 2009). Second, presynaptic axonal activity and postsynaptic glutamate receptor activity are known to increase extracellular potassium, which depolarises the astrocytic membrane (Poolos *et al*., 1987; Meeks & Mennerick, 2007; Ge & Duan, 2007; Henneberger & Rusakov, 2012; Shih *et al*., 2013; Armbruster *et al*., 2022). In line with both mechanisms, ionotropic glutamate receptor and glutamate transporter blockade prevented the activity-dependent glycine increase in our experiments whereas local depolarisation and activation of glutamate uptake were sufficient to induce glycine release from astrocytes, which express GlyT1 in the hippocampus (Zafra *et al*., 1995; Cubelos *et al*., 2005). The involved ionotropic glutamate receptors are most likely located in neurons, because astrocytic Na+ responses to glutamate application are not sensitive to ionotropic receptor blockade in this brain region (Ziemens *et al*., 2019). Together, our findings support a model in which astrocytic glutamate uptake and depolarization associated with neuronal glutamate receptor activation favour the reversal of astrocytic GlyT1, thereby generating activity-dependent extracellular glycine signals.

An interesting question is how far glycine can spread after its astrocytic release driven by local synaptic activity (Oliveira *et al*., 2026). Its direct coupling to glutamate uptake and receptor driven depolarisation suggest that astrocytic glycine release is controlled on the level of individual synapses, similar to astrocytic glutamate uptake for instance (Armbruster *et al*., 2016; Herde *et al*., 2020). It’s interesting in that regard that a proteomic analysis of striatal astrocytic subcompartments found GlyT1 especially in proximity to glutamate transporters and in fine processes (Soto *et al*., 2023). Glycine uptake at nearby inactive synaptic connections could spatially constrain an extracellular glycine signal further. Our experiments in tissue with mosaic astrocytic GlyT1 expression suggest that the spatial scale of regulation is on the level of individual astrocytes or below, but improvements in glycine imaging are required to study this further.

Having identified astrocytic GlyT1 as the glycine-release mechanism, we explored the functional implications. Here, it needs to be kept in mind that the vast majority of the GlyFS-reported glycine increases originates from extrasynaptic space because it is anchored non-selectively in extracellular space (Zhang *et al*., 2018). Whether the glycine increase generated by astrocytic GlyT1 propagates into the synaptic cleft and/or whether neuronal GlyT1 controls that extracellular compartments are open question that cannot be resolved with the current imaging approach. These are important questions because neuronal glycine transporters could control glycine levels in the cleft independently of extrasynaptic space (Cubelos *et al*., 2005; Yee *et al*., 2006; Papouin *et al*., 2012). Irrespective of this, the major cellular signalling mechanisms involving glycine in this circuit are via NMDA receptors, either by acting on the NMDA receptor co-agonist site (Johnson & Ascher, 1987; Bergeron *et al*., 1998) or by activating GluN3A-containing NMDA receptors (Bossi *et al*., 2023; Hurley *et al*., 2024; Pizzamiglio *et al*., 2025), and via inhibitory glycine receptors (GlyRs) (Chattipakorn & McMahon, 2002; Keck *et al*., 2008; Bohmbach *et al*., 2026). Because glycine actions through all of them can alter synaptic long-term potentiation (LTP) (Martina *et al*., 2004; Chen *et al*., 2011; Papouin *et al*., 2012; Hurley *et al*., 2024; Pizzamiglio *et al*., 2025), we investigated whether astrocytic GlyT1 deletion altered LTP and observed enhanced potentiation. This genotype-dependent difference was no longer detectable in the presence of strychnine, implicating GlyR-mediated signalling in the regulation of LTP by astrocytic GlyT1. Therefore, activity-dependent glycine release during LTP induction most likely dampens neuronal excitability through GlyRs (Keck *et al*., 2008) and thereby limits LTP. In contrast, glycine actions through postsynaptic NMDA receptors on CA1 pyramidal cells are expected to have the opposite effect, i.e. to favour LTP. While we have not established the cellular localization of the involved GlyRs or tested the potential role of glycine-sensitive receptors in interneurons, our findings are consistent with a scenario, in which elevated activity of glutamatergic synapses is translated by astrocytes into a time-locked local inhibition of CA1 pyramidal cells through GlyR activation that limits LTP. This could be understood as an astrocyte-mediated type of feed-forward inhibition.

The role of astrocytic glycine release in LTP prompted us to test if its suppression changes the performance of mice in a hippocampus-dependent spatial memory task, i.e. the novel object location task (OLM). Object location memory measured by the discrimination index was intact in sham animals but absent when GlyT1 was removed from astrocytes. This ability of an astrocytic mechanism to support hippocampus dependent memory is in line with previous reports that associate specific types of astrocytic signalling with distinct effects on memory types and time points after memory acquisition, for review see (Bohmbach *et al*., 2023). A general role of GlyT1 function in memory formation has also been reported previously. For example, mice heterozygous for GlyT1 were shown to outperform wildtype littermates in the Morris water maze (Tsai *et al*., 2004), and acute pharmacological GlyT1 inhibition modifies reference memory (Manahan-Vaughan *et al*., 2008). However, the specific role of astrocytic GlyT1 has not been tested to our knowledge. This is an important distinction, because, unlike acute pharmacological GlyT1 inhibition, astrocytic GlyT1 deletion did not produce a statistically detectable increase in resting extracellular glycine while eliminating the detectable HFS-induced glycine response. In acute slices, we have observed a boost of CA3-CA1 LTP, using field recording, in the GlyT1 aKO model, which raises the question if that can explain the behavioural change, despite the many open questions about the relationship between synaptic plasticity and memory acquisition, retention and recall (Humeau & Choquet, 2019). An increase of hippocampal LTP and impaired spatial memory has been reported before, for example for mutations of the synaptic proteins PSD95 and CaMKIIα (Migaud *et al*., 1998; Pan *et al*., 2025). A potential explanation for our observation is that releasing the glycinergic brake on LTP leads to a more widespread potentiation or saturation of synaptic weights that reduces the specificity of spatial memory encoding of the hippocampal circuit (Moser *et al*., 1998), although our GlyT1 aKO is not restricted to the hippocampus and GlyT1-deficiency of astrocytes elsewhere could contribute.

We have explored activity-dependent glycine release in CA1 stratum radiatum, which displays very sparse innervation by glycinergic axons (Zeilhofer *et al*., 2005; Fenech *et al*., 2024). Because of the region-dependence of glycinergic innervation and of glycine transporter expression (Zafra *et al*., 1995; Zeilhofer *et al*., 2005; Fenech *et al*., 2024), there are likely significant differences between brain regions regarding the relative contribution of astrocytic glycine release through GlyT1 to activity-dependent glycinergic signalling and concerning the specific roles of astrocytes and neurons for extracellular glycine homeostasis. This heterogeneity is likely important beyond brain physiology. Glycine signalling and glycine transporter inhibition have been investigated in numerous neurological and psychiatric disorders (e.g. schizophrenia, neurodegeneration, epilepsy and stroke) with limited clinical success (Pinna & Pałasz, 2026). Our observations indicate that non-selective GlyT1 inhibition will increase extracellular glycine levels, which can counteract a disease-related NMDA receptor hypofunction. However, it will also inhibit astrocytic glycine release, which may have disadvantageous effects.

## Methods

### Animals

All experiments involving animals were performed in full compliance with regulations on animal experimentation from the European Union, the University of Bonn and the Landesamt für Verbraucherschutz und Ernährung (LAVE) in North Rhine-Westphalia (Germany). Experiments were performed using male Wistar rats and male C57BL/6N mice between postnatal day (P) 21 and P35. Transgenic Aldh1l1CreERT2 (Srinivasan *et al*., 2016) x GlyT1 fl/fl (Eulenburg *et al*., 2010) x flox-stop-tdTomato (Madisen *et al*., 2010) mice with a C57BL/6N background were used at P42 to P60. Both sexes were included in the transgenic mice experiments to reduce the size of the breeding colony. To induce cre-dependent recombination, three-week-old mice received i.p. sham (vehicle only) or tamoxifen (100 mg/kg) injections for five consecutive days (1 injection per day). Experiments were performed 2 to 4 weeks after the first injection. All animals were housed under a 12 h light/dark cycle with food and water ad libitum (RT 22° C, air humidity 50-70%).

### Hippocampal slices

Animals were anesthetized using isoflurane and decapitated according to institutional guidelines. Immediately after decapitation, the brain was removed, dissected, and sliced. Acute brain slices were prepared as previously described (Anders *et al*., 2014). 350-µm-thick slices were obtained from Wistar rats, and 300 µm slices from mice. Horizontal slices were prepared in an ice-cold slicing solution (containing in mM: NaCl 60, sucrose 105, KCl 2.5, MgCl_2_ 7, NaH_2_PO_4_ 1.25, ascorbic acid 1.3, sodium pyruvate 3, Na HCO_3_ 26, CaCl_2_ 0.5, and glucose 10; adjusted to 300-310 mOsm/l) and stored in the same solution at 34 °C for 15 min. Afterwards, slices were transferred to an storage chamber with artificial cerebrospinal fluid (aCSF; in mM: NaCl 131, KCl 2.5, MgSO_4_ 1.3, NaH_2_PO_4_ 1.25, NaHCO_3_ 21, CaCl_2_ 2, glucose 10; adjusted to 297-303 mOsm/l) at room temperature. Slices were allowed to recover for at least 60 min before the start of the experiment. All solutions were continuously bubbled with 95% O_2_/5% CO_2_, and all recordings were performed at 32-35 °C.

### Electrophysiological recordings

Field EPSPs (fEPSPs) were recorded from the CA1 stratum radiatum using standard glass patch pipettes filled with aCSF and/or GlyFS as indicated. Schaffer collaterals were stimulated with a bipolar concentric stimulation electrode placed in the stratum radiatum at the border between CA2/3 and CA1. For LTP experiments, the stimulus intensity was set to obtain about 50% of the maximum fEPSP amplitude; stimuli were delivered every 30 s and stable baseline responses were recorded for at least 10 min before LTP induction. LTP was induced with three trains of high frequency stimulation (HFS; 100 pulses at 100 Hz), delivered 60 s apart. The fEPSP slope was subsequently monitored for at least 30 min. For experiments on glycine release during HFS, the stimulus intensity was set to 200 µA. Slices not displaying prominent fEPSP at low-to-moderate stimulus intensities (20-50 µA) were discarded. Data were recorded with Multiclamp 700B amplifiers, digitized (40 kHz), and stored for offline analysis.

### Pharmacology

The following drugs were used: D-APV (50 µM, Abcam), NBQX (10 µM, Tocris), TTX (1 µM, Tocris), NFPS (5 µM, Tocris), NEG (200 µM, abcr), sarcosine (1 mM, thermofisher), DL-TBOA (200 µM, Biotechne), TFB-TBOA (200 nM, Tocris), UCPH101 (10 µM, Tocris), WAY213613 (200 nM, Tocris), strychnine (1 µM). DL-TBOA, UCPH101 and WAY213613 were dissolved in DMSO (final DMSO concentration in aCSF 0.05%). All drugs were bath-applied unless otherwise indicated. Pressure pulse applications of D-aspartate (1 mM, Aldrich), KCl (10 mM, AppliChem) and glycine (5 mM, Roth) were performed through a glass micropipette and a pneumatic drug ejection system PDES-02TX (1 s,10 psi). The membrane impermeable dye Alexa Fluor 633 hydrazide (10 µM, Invitrogen) was added to all the pressure-applied solutions to optically confirm the application.

### Two-photon excitation fluorescence microscopy

Two-photon excitation sensor imaging was performed as previously described (Zhang *et al*., 2018). GlyFS was imaged at an excitation wavelength of 800 nm, and tdTomato at 950 nm. The laser power was adjusted according to recording depth to obtain fluorescence intensities comparable to those recorded at the slice surface with 2 mW under the objective (Olympus 25x, NA 1.05). Imaging was conducted using an FV10MP two-photon microscopy system (Olympus) equipped with a 25× (NA 1.05) objective (Olympus) and coupled to a femtosecond pulsed laser (Vision S, Coherent). Emission was collected through bandpass filters for CFP (460-500 nm) and YFP (520-560 nm), with an additional emission filter enabling acquisition of a far-red channel (600-675 nm). Photons emitted by ECFP and Venus of GlyFS were collected with photomultiplier tubes connected to a single photon counting board (Picoharp, Picoquant). Photon arrival times were recorded with Symphotime 1.5 software (Picoquant).

GlyFS imaging was performed in frame and line scan modes. Frame scanning (512 x 512 pixels, ∼0.3 μm/pixel, 4 µs/pixel, 0.5 to 1 Hz) was performed to estimate extracellular glycine resting levels. Image stacks (20 images over 32 s) were acquired once per minute for 5 minutes. Line scan imaging (512 pixels corresponding to ∼ 150 μm, 4 µs/pixel, 3.14 ms per line was performed to evaluate extracellular glycine transients during HFS and local pressure pulse application experiments. Detected photons were counted for each detector channel, scan position (x, y), and frame or line number. A GlyFS enriched region of interest (ROI) was selected in a reconstructed intensity image, and a separate background ROI was defined to measure non-sample counts. For each frame or line, the photon counts were obtained per channel and background corrected. The ECFP/Venus fluorescence intensity ratio was then calculated from the corrected photon counts detected in the region or line segment of interest.

### GlyFS imaging in acute hippocampal slices

Experiments were performed as previously described (Zhang *et al*., 2018). Prior to the experiments, GlyFS-streptavidin complexes were formed by incubating GlyFS (100 μM) with streptavidin (12.5 μM, Thermo Scientific) in PBS at 4°C for at least 12 h. To anchor GlyFs to cell surfaces, acute hippocampal slices were incubated with 50 µM Sulfo-NHS EZ Link Biotin (Thermo Fisher) in aCSF at RT for 1 hour. Then, slices were transferred to a submersion-type recording chamber and superfused with aCSF at 32-35 °C. Using a standard patch pipette (2-5 MΩ resistance) backfilled with the sensor solution, GlyFS was gently injected into the CA1 stratum radiatum of biotinylated slices at a depth of 70 to 100 μm. GlyFS-injected acute slices were allowed to recover for 10 min before any further manipulation. Recordings were performed at a depth of 60-80 μm below the slice surface. Glycine (5 mM) was bath-applied at the end of all experiments to determine R_MAX_ (GlyFS donor/acceptor fluorescence intensity ratio at saturating concentrations of glycine, **Fig. 1c**). All measurements of extracellular glycine levels were normalized to R_MAX_ and expressed as R/R_MAX_.

### Behavioural tests

Handling, habituation and object location memory (OLM) tests were performed in a separate, quiet room lit with dimmed red light. All experiments were performed such that their time matched that of acute slice recordings (late light phase). Handling (5 days) began on the fifth day after the last tamoxifen injection and was followed by habituation to the arena. Habituation (3 days) and the open field test (first day of habituation) took place in a square arena (40 x 40 cm) with 40-cm-high walls. For the analysis of anxiety-related behaviour, an outer zone of an 8 cm wide border and an inner zone of 24 x 24 cm were defined. The same arena was used for testing OLM with a pair of identical objects (plastic cylinders, diameter: 2.2 cm, height: 8.2 cm). Objects were placed in the corners of the arena, 10 cm away from the walls. During the acquisition phase, mice were allowed to freely explore the objects for 10 minutes; during the test phase (10 min), one object was relocated to a novel position within the arena. The position of the objects during training and test was randomized. Two weeks after the last tamoxifen injection, the OLM test was conducted with a 3-hour interval between acquisition and test.

DeepLabCut (DLC, version 2.2) was used for body part tracking (Mathis *et al*., 2018). Specifically, 19 frames were extracted from 27 videos using k-means based sampling. The selected frames were manually labeled to define the objects and mouse body parts: neck and nose. A ResNet-50 based neural network was then trained for 300,000 iterations. The network was trained on 95% of the labeled frames, while 5% were reserved as the test set for performance evaluation. Initial model performance was assessed from training and test error metrics and by visual inspection of the tracking quality across videos. Outlier frames were then extracted within DLC and manually relabeled to improve tracking accuracy. The refined dataset, including the newly corrected outlier frames (828 frames in total), was used for re-training of the network. The retrained network achieved a test error of 3.03 pixels (0.19 cm) and was subsequently used to analyze the full experimental dataset. Raw DLC output files, containing the coordinates of each body part marker and the network confidence likelihood per frame, were further analyzed using custom written MATLAB scripts. A network confidence likelihood threshold of 0.85 was applied to all body part coordinates.

Locomotion metrics were derived from the movement of the neck marker point between consecutive frames. The exploration area was defined around each object centre with a radius equal to the object radius plus 2 cm. Exploratory behaviour was defined in frames in which the nose fell within the exploration area and the angle between the neck-to-nose and neck-to-object vectors was below the orientation threshold of 45 degrees, with valid neck and nose points detected in that frame (Piterkin *et al*., 2008). The relative exploration time was calculated as the ratio of the time mice spent exploring both objects during the test to the total time they spent exploring the objects during the acquisition phase. The discrimination index was then calculated as the difference between the exploration time of the displaced and of the stationary object, normalized to the total exploration time of both objects. One animal showed a discrimination index of ± 0.20 during training and was therefore considered to have a significant location/object bias and excluded from further analysis (Vogel-Ciernia & Wood, 2014).

### Statistics

All data are reported as the mean ± standard error of the mean (SEM). For experiments in acute brain slices, one experiment was performed per slice. Data were obtained from one to three acute slices per animal and were processed and analyzed as described above. All statistical analyses were performed using OriginPro 2025 (OriginLab, Norhapton, MA, USA). All data were tested for normal distribution using the Shapiro Wilk test. Comparisons between two groups were performed using the Student’s t-test (paired or unpaired, as appropriate), or; when normality was rejected, the Mann-Whitney U-test. Comparisons among multiple groups were done using ANOVA, repeated measures (RM) ANOVA (followed by Dunnettꞌs or Tukeyꞌs post hoc tests) or Friedman ANOVA, as appropriate. All tests were two-sided. P values are indicated in the graphs (* P < 0.05, ** P < 0.01, *** P < 0.001), and exact P values are provided in figure legends.

## Acknowledgements

We are grateful to Pierre Paoletti (Paris, France) for insightful comments on an earlier version of the manuscript. We thank Gerald Seifert and Erik Sommer for excellent support regarding transgenic animals. The work was supported by the German Research Foundation (DFG, HE6949/05, HE6949/08, SFB1089 B3, to C.H.).

## Author Contributions

J.F. performed most experiments and analyses. P.U. contributed to the design and analysis of glycine imaging experiments. K.B. participated in the design and analysis of behavioural experiments. C.J. and V.E. contributed to glycine imaging and GlyT1-related analyses, respectively. C.H. designed the study and experiments and analysed data. J.F. and C.H. wrote the initial version of the manuscript to which all authors then contributed.

## Data Availability Statement

All data supporting the findings of this study are available within the paper and its supplementary information. Additional data are available on request from the corresponding author.

## Supplementary material

**Supplementary figure 1.**
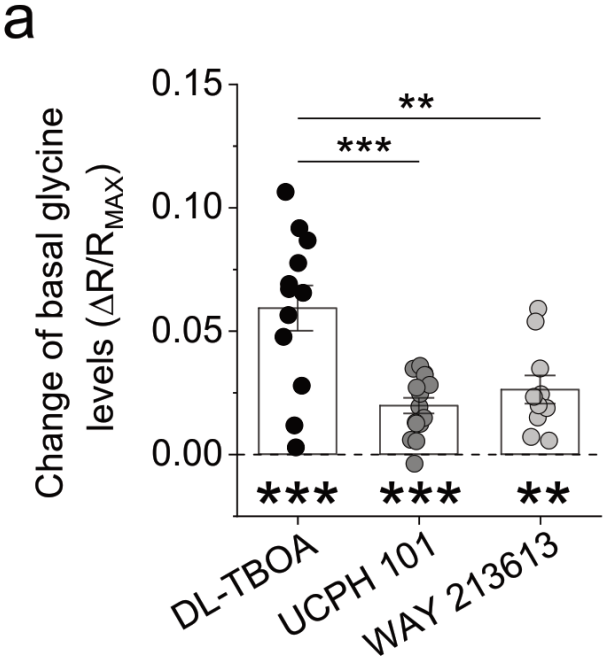
Inhibition of glutamate uptake has a transporter-dependent effect on resting glycine. Analysis of data presented in Fig. 1. The relative change of the extracellular glycine levels after application of the glutamate transporter inhibitors was quantified. All inhibitors increased the basal glycine concentration (P < 0.001, < 0.001, = 0.0013 from left to right, one population t-tests, n = 12, 15 and 10, respectively). The effect of the GLAST inhibitor UCPH 101, and of the GLT-1 inhibitor WAY 213613, were less than that of the broad glutamate transporter inhibitor DL-TBOA (P < 0.001, one-way ANOVA, P < 0.001 for post hoc Tukey test DL-TBOA vs. UCPH, P = 0.0033 for post hoc Tukey test DL-TBOA vs. WAY 213613, P = 0.75 for UCPH 101 vs WAY 213613).

**Supplementary figure 2.**
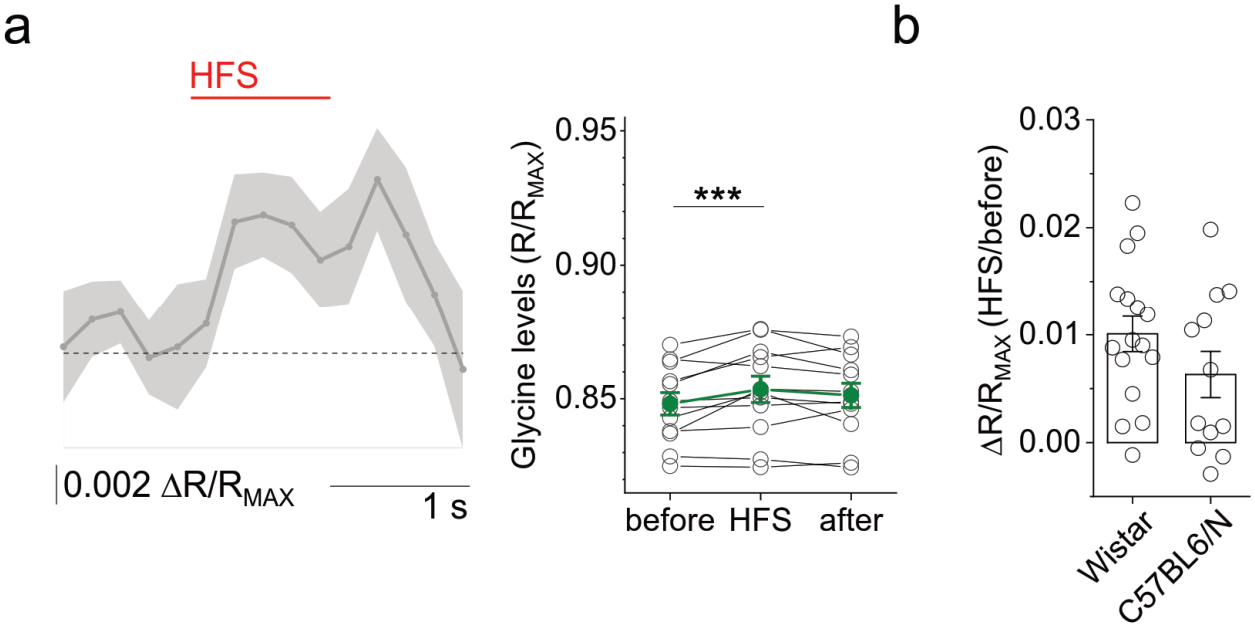
Activity-dependent glycine release in acute hippocampal slices from C57BL/6N mice. **a)** Extracellular glycine levels were monitored for one second before, during and after a single high frequency stimulation (HFS, 100 Hz for 1 s) of Schaffer collateral CA3-CA1 synapses. Left panel: Time course of extracellular glycine changes. Line and shaded area represent mean ± SEM. Right panel: A significant glycine increase was detected during HFS (P = 0.023 one-way RM ANOVA, P = 0.013 post-hoc Dunnett test before vs. HFS, n = 12, before: 0.848 ± 0.0042, HFS: 0.853 ± 0.0050, after: 0.851 ± 0.0045). **b)** Extracellular glycine changes (ΔR/R_MAX_) induced by HFS in CA1 stratum radiatum from acute hippocampal slices from Wistar rats and C57BL/6N mice was not significantly different between species (P = 0.167, unpaired t-test, Wistar rats: 0.0101 ± 0.002, C57BL/6N: 0.0063 ± 0.0021, n = 16 and 12).

**Supplementary figure 3.**
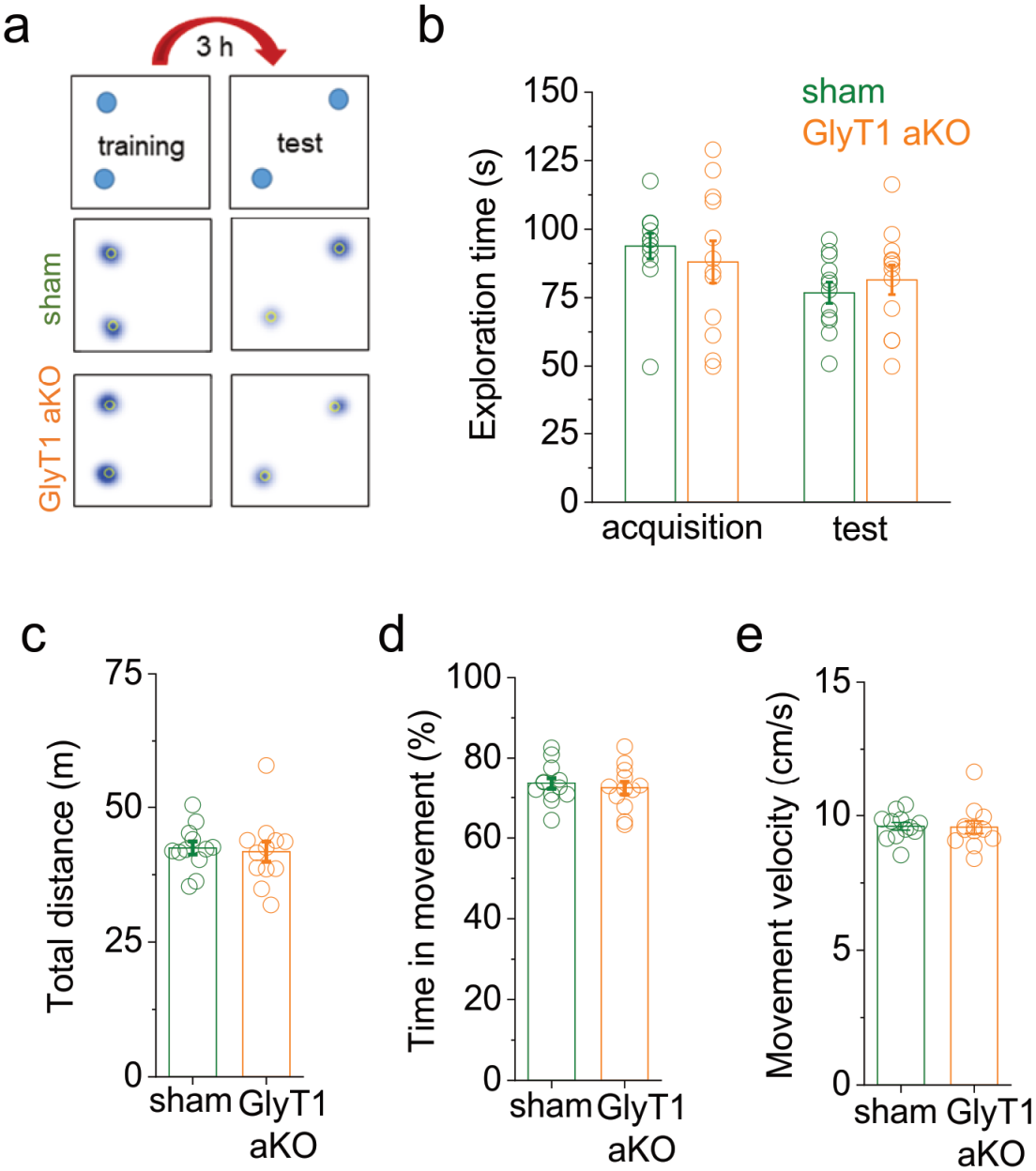
Additional analyses of the novel object location (OLM) tests. **a)** Example of exploration during the OLM test. Upper panel: learning phase with two objects, test phase 3 h later with one object moved. Representative heat maps of nose positions during exploration in the learning and test phases are shown for sham (middle panel) and GlyT1 aKO mice (bottom panel). The object configuration in the arena was randomized but for visual consistency the displaced object is shown on the right side of the arena. **b)** Exploration time during the training/acquisition phase and test phase. Exploration times did not differ between sham and GlyT1 aKO groups during both phases (P = 0.526 and 0.484, unpaired t-tests, n = 12 mice per group, training: sham 93.84 ± 4.66 s, GlyT1 aKO 88.02 ± 7.71 s, test: sham 76.76 ± 3.89 s, GlyT1 aKO 81.5 ± 5.39 s). **c)** Total distance travelled within 10 minutes of free exploration in the test phase. No difference in the total distance travelled between sham and GlyT1 aKO mice (P = 0.76, unpaired t-test, sham 42.44 ± 1.21 m, GlyT1 aKO 41.76 ± 1.87 m, n = 12 mice per group). **d)** Time in movement during the test phase did not differ between sham and GlyT1 aKO mice (P = 0.60, unpaired t-test, sham 73.59 ± 1.43 %, GlyT1 aKO 72.42 ± 1.64 %, n = 12 mice per group). **e)** Movement velocity during the test phase did not differ between sham and GlyT1 aKO mice (P = 0.90, unpaired t-test sham 9.60 ± 0.14 cm/s, GlyT1 aKO 9.57 ± 0.23 cm/s; n = 12 mice per group).

## References

Anders S, Minge D, Griemsmann S, Herde MK, Steinhäuser C & Henneberger C (2014). Spatial properties of astrocyte gap junction coupling in the rat hippocampus. Phil Trans R Soc B 369, 20130600.

Armbruster M, Hanson E & Dulla CG (2016). Glutamate Clearance Is Locally Modulated by Presynaptic Neuronal Activity in the Cerebral Cortex. J Neurosci 36, 10404–10415.

Armbruster M, Naskar S, Garcia JP, Sommer M, Kim E, Adam Y, Haydon PG, Boyden ES, Cohen AE & Dulla CG (2022). Neuronal activity drives pathway-specific depolarization of peripheral astrocyte processes. Nat Neurosci 25, 607–616.

Aubrey KR & Vandenberg RJ (2001). N[3-(4′-fluorophenyl)-3-(4′-phenylphenoxy)propyl]sarcosine (NFPS) is a selective persistent inhibitor of glycine transport. Br J Pharmacol 134, 1429–1436.

Aubrey KR, Vandenberg RJ & Clements JD (2005). Dynamics of Forward and Reverse Transport by the Glial Glycine Transporter, Glyt1b. Biophysical Journal 89, 1657–1668.

Berger AJ, Dieudonné S & Ascher P (1998). Glycine Uptake Governs Glycine Site Occupancy at NMDA Receptors of Excitatory Synapses. Journal of Neurophysiology 80, 3336–3340.

Bergeron R, Meyer TM, Coyle JT & Greene RW (1998). Modulation of N-methyl-D-aspartate receptor function by glycine transport. Proc Natl Acad Sci USA 95, 15730–15734.

Bohmbach K, Bauer V & Henneberger C (2026). Glycine and glycine transport control dendritic excitability and spiking. Prog Neurobiol 256, 102856.

Bohmbach K, Henneberger C & Hirrlinger J (2023). Astrocytes in memory formation and maintenance. Essays Biochem 67, 107–117.

Bossi S, Pizzamiglio L & Paoletti P (2023). Excitatory GluN1/GluN3A glycine receptors (eGlyRs) in brain signaling. Trends Neurosci 46, 667–681.

Bushong EA, Martone ME, Jones YZ & Ellisman MH (2002). Protoplasmic astrocytes in CA1 stratum radiatum occupy separate anatomical domains. J Neurosci 22, 183–192.

Chattipakorn SC & McMahon LL (2002). Pharmacological Characterization of Glycine-Gated Chloride Currents Recorded in Rat Hippocampal Slices. Journal of Neurophysiology 87, 1515–1525.

Chen L, Muhlhauser M & Yang CR (2003). Glycine Tranporter-1 Blockade Potentiates NMDA-Mediated Responses in Rat Prefrontal Cortical Neurons In Vitro and In Vivo. Journal of Neurophysiology 89, 691–703.

Chen R-Q, Wang S-H, Yao W, Wang J-J, Ji F, Yan J-Z, Ren S-Q, Chen Z, Liu S-Y & Lu W (2011). Role of Glycine Receptors in Glycine-Induced LTD in Hippocampal CA1 Pyramidal Neurons. Neuropsychopharmacology 36, 1948–1958.

Cubelos B, Giménez C & Zafra F (2005). Localization of the GLYT1 glycine transporter at glutamatergic synapses in the rat brain. Cereb Cortex 15, 448–459.

Danbolt NC (2001). Glutamate uptake. Prog Neurobiol 65, 1–105.

Diamond JS, Bergles DE & Jahr CE (1998). Glutamate release monitored with astrocyte transporter currents during LTP. Neuron 21, 425–433.

Endo F, Kasai A, Soto JS, Yu X, Qu Z, Hashimoto H, Gradinaru V, Kawaguchi R & Khakh BS (2022). Molecular basis of astrocyte diversity and morphology across the CNS in health and disease. Science 378, eadc9020.

Eulenburg V, Retiounskaia M, Papadopoulos T, Gomeza J & Betz H (2010). Glial glycine transporter 1 function is essential for early postnatal survival but dispensable in adult mice. Glia 58, 1066–1073.

Fenech C, Winters BL, Otsu Y & Aubrey KR (2024). Supraspinal glycinergic neurotransmission in pain: A scoping review of current literature. J Neurochem 168, 3663–3684.

Ge W-P & Duan S (2007). Persistent enhancement of neuron-glia signaling mediated by increased extracellular K+ accompanying long-term synaptic potentiation. J Neurophysiol 97, 2564–2569.

Haustein MD, Kracun S, Lu X-H, Shih T, Jackson-Weaver O, Tong X, Xu J, Yang XW, O’Dell TJ, Marvin JS, Ellisman MH, Bushong EA, Looger LL & Khakh BS (2014). Conditions and Constraints for Astrocyte Calcium Signaling in the Hippocampal Mossy Fiber Pathway. Neuron 82, 413–429.

Henneberger C & Rusakov DA (2012). Monitoring local synaptic activity with astrocytic patch pipettes. Nat Protoc 7, 2171–2179.

Herde MK, Bohmbach K, Domingos C, Vana N, Komorowska-Müller JA, Passlick S, Schwarz I, Jackson CJ, Dietrich D, Schwarz MK & Henneberger C (2020). Local Efficacy of Glutamate Uptake Decreases with Synapse Size. Cell Rep 32, 108182.

Huang H, Barakat L, Wang D & Bordey A (2004). Bergmann glial GlyT1 mediates glycine uptake and release in mouse cerebellar slices. J Physiol 560, 721–736.

Humeau Y & Choquet D (2019). The next generation of approaches to investigate the link between synaptic plasticity and learning. Nat Neurosci 22, 1536–1543.

Hurley EP, Mukherjee B, Fang LZ, Barnes JR, Barron JC, Nafar F, Hirasawa M & Parsons MP (2024). GluN3A and excitatory glycine receptors in the adult hippocampus. J Neurosci; DOI: 10.1523/JNEUROSCI.0401-24.2024.

Johnson JW & Ascher P (1987). Glycine potentiates the NMDA response in cultured mouse brain neurons. Nature 325, 529–531.

Keck T, Lillis KP, Zhou Y-D & White JA (2008). Frequency-dependent glycinergic inhibition modulates plasticity in hippocampus. J Neurosci 28, 7359–7369.

Kopach O, Zheng K & Rusakov DA (2020). Optical monitoring of glutamate release at multiple synapses in situ detects changes following LTP induction. Molecular Brain 13, 39.

Laboute T, Zucca S, Holcomb M, Patil DN, Garza C, Wheatley BA, Roy RN, Forli S & Martemyanov KA (2023). Orphan receptor GPR158 serves as a metabotropic glycine receptor: mGlyR. Science 379, 1352–1358.

Langer J & Rose CR (2009). Synaptically-induced sodium signals in hippocampal astrocytes in situ. J Physiol 587, 5859–5877.

Le Bail M, Martineau M, Sacchi S, Yatsenko N, Radzishevsky I, Conrod S, Ait Ouares K, Wolosker H, Pollegioni L, Billard J-M & Mothet J-P (2015). Identity of the NMDA receptor coagonist is synapse specific and developmentally regulated in the hippocampus. Proc Natl Acad Sci USA 112, E204–213.

Legendre P (2001). The glycinergic inhibitory synapse. *CMLS*, Cell Mol Life Sci 58, 760–793.

Madisen L, Zwingman TA, Sunkin SM, Oh SW, Zariwala HA, Gu H, Ng LL, Palmiter RD, Hawrylycz MJ, Jones AR, Lein ES & Zeng H (2010). A robust and high-throughput Cre reporting and characterization system for the whole mouse brain. Nat Neurosci 13, 133–140.

Manahan-Vaughan D, Wildförster V & Thomsen C (2008). Rescue of hippocampal LTP and learning deficits in a rat model of psychosis by inhibition of glycine transporter-1 (GlyT1). Eur J Neurosci 28, 1342–1350.

Martina M, Gorfinkel Y, Halman S, Lowe JA, Periyalwar P, Schmidt CJ & Bergeron R (2004). Glycine transporter type 1 blockade changes NMDA receptor-mediated responses and LTP in hippocampal CA1 pyramidal cells by altering extracellular glycine levels. J Physiol 557, 489–500.

Mathis A, Mamidanna P, Cury KM, Abe T, Murthy VN, Mathis MW & Bethge M (2018). DeepLabCut: markerless pose estimation of user-defined body parts with deep learning. Nat Neurosci 21, 1281–1289.

Meeks JP & Mennerick S (2007). Astrocyte membrane responses and potassium accumulation during neuronal activity. Hippocampus 17, 1100–1108.

Migaud M, Charlesworth P, Dempster M, Webster LC, Watabe AM, Makhinson M, He Y, Ramsay MF, Morris RGM, Morrison JH, O’Dell TJ & Grant SGN (1998). Enhanced long-term potentiation and impaired learning in mice with mutant postsynaptic density-95 protein. Nature 396, 433–439.

Moser EI, Krobert KA, Moser MB & Morris RG (1998). Impaired spatial learning after saturation of long-term potentiation. Science 281, 2038–2042.

Oliveira JF, Agarwal A, Beckervordersandforth R, Curreli S, Denizot A, Dulla C, Enger R, Goda Y, Goshen I, Holt MG, Nimmerjahn A, Perea G, Scimemi A & Henneberger C (2026). The multiple scales of astrocytic functional units. Nat Neurosci 29, 1279–1292.

Pan M et al. (2025). A hyper-activatable CAMK2A variant associated with intellectual disability causes exaggerated long-term potentiation and learning impairments. Transl Psychiatry 15, 95.

Papouin T, Ladépêche L, Ruel J, Sacchi S, Labasque M, Hanini M, Groc L, Pollegioni L, Mothet J-P & Oliet SHR (2012). Synaptic and Extrasynaptic NMDA Receptors Are Gated by Different Endogenous Coagonists. Cell 150, 633–646.

Pinna A & Pałasz A (2026). Modulation of glycine transporters as a novel therapeutic strategy in neuropsychiatry. Psychopharmacology 243, 495–512.

Piterkin P, Cole E, Cossette M-P, Gaskin S & Mumby DG (2008). A limited role for the hippocampus in the modulation of novel-object preference by contextual cues. Learn Mem 15, 785–791.

Pizzamiglio L, Morice E, Cardoso C, Bossi S, Mailhes-Hamon C, Heimendahl M von, Girardeau G & Paoletti P (2025). Excitatory glycine receptors control ventral hippocampus synaptic plasticity and anxiety-related behaviors. Proc Natl Acad Sci USA 122, e2501118122.

Poolos NP, Mauk MD & Kocsis JD (1987). Activity-evoked increases in extracellular potassium modulate presynaptic excitability in the CA1 region of the hippocampus. J Neurophysiol 58, 404–416.

Rose CR, Felix L, Zeug A, Dietrich D, Reiner A & Henneberger C (2017). Astroglial Glutamate Signaling and Uptake in the Hippocampus. Front Mol Neurosci 10, 451.

Roux MJ & Supplisson S (2000). Neuronal and glial glycine transporters have different stoichiometries. Neuron 25, 373–383.

Shih P-Y, Savtchenko LP, Kamasawa N, Dembitskaya Y, McHugh TJ, Rusakov DA, Shigemoto R & Semyanov A (2013). Retrograde Synaptic Signaling Mediated by K+ Efflux through Postsynaptic NMDA Receptors. Cell Reports 5, 941–951.

Sipilä ST, Spoljaric A, Virtanen MA, Hiironniemi I & Kaila K (2014). Glycine Transporter-1 Controls Nonsynaptic Inhibitory Actions of Glycine Receptors in the Neonatal Rat Hippocampus. J Neurosci 34, 10003–10009.

Soto JS, Jami-Alahmadi Y, Chacon J, Moye SL, Diaz-Castro B, Wohlschlegel JA & Khakh BS (2023). Astrocyte–neuron subproteomes and obsessive–compulsive disorder mechanisms. Nature 616, 764–773.

Srinivasan R, Lu T-Y, Chai H, Xu J, Huang BS, Golshani P, Coppola G & Khakh BS (2016). New Transgenic Mouse Lines for Selectively Targeting Astrocytes and Studying Calcium Signals in Astrocyte Processes In Situ and In Vivo. Neuron 92, 1181–1195.

Supplisson S (2024). Dynamic role of GlyT1 as glycine sink or source: Pharmacological implications for the gain control of NMDA receptors. Neuroscience; DOI: 10.1016/j.neuroscience.2024.07.037.

Tsai G, Ralph-Williams RJ, Martina M, Bergeron R, Berger-Sweeney J, Dunham KS, Jiang Z, Caine SB & Coyle JT (2004). Gene knockout of glycine transporter 1: Characterization of the behavioral phenotype. Proc Natl Acad Sci USA 101, 8485–8490.

Vogel-Ciernia A & Wood MA (2014). Examining Object Location and Object Recognition Memory in Mice. Curr Prot Neurosci 69, 8.31.1-8.31.17.

Werdehausen R, Mittnacht S, Bee LA, Minett MS, Armbruster A, Bauer I, Wood JN, Hermanns H & Eulenburg V (2015). The lidocaine metabolite N-ethylglycine has antinociceptive effects in experimental inflammatory and neuropathic pain. Pain 156, 1647–1659.

Yee BK, Balic E, Singer P, Schwerdel C, Grampp T, Gabernet L, Knuesel I, Benke D, Feldon J, Mohler H & Boison D (2006). Disruption of Glycine Transporter 1 Restricted to Forebrain Neurons Is Associated with a Procognitive and Antipsychotic Phenotypic Profile. J Neurosci 26, 3169–3181.

Zafra F, Aragón C, Olivares L, Danbolt NC, Giménez C & Storm-Mathisen J (1995). Glycine transporters are differentially expressed among CNS cells. J Neurosci 15, 3952–3969.

Zeilhofer HU, Studler B, Arabadzisz D, Schweizer C, Ahmadi S, Layh B, Bösl MR & Fritschy J-M (2005). Glycinergic neurons expressing enhanced green fluorescent protein in bacterial artificial chromosome transgenic mice. J Comp Neurol 482, 123–141.

Zhang WH, Herde MK, Mitchell JA, Whitfield JH, Wulff AB, Vongsouthi V, Sanchez-Romero I, Gulakova PE, Minge D, Breithausen B, Schoch S, Janovjak H, Jackson CJ & Henneberger C (2018). Monitoring hippocampal glycine with the computationally designed optical sensor GlyFS. Nat Chem Biol 14, 861–869.

Ziemens D, Oschmann F, Gerkau NJ & Rose CR (2019). Heterogeneity of Activity-Induced Sodium Transients between Astrocytes of the Mouse Hippocampus and Neocortex: Mechanisms and Consequences. J Neurosci 39, 2620–2634.

